# Temporal dynamics of whole-brain connectivity states are associated with positive symptom dimensions in schizophrenia-spectrum disorders: a resting-state fMRI study

**DOI:** 10.64898/2026.12.11.772065

**Authors:** Ehsan Farzadnia, Marco Simões, Vince D. Calhoun

## Abstract

The neural basis of positive psychotic symptoms remains poorly understood, partly due to the heterogeneity of schizophrenia and inconsistent findings across studies. To address this gap, we investigated whether state-specific network connectivity tracks symptom severity. In 83 patients (including 61 who were medicated), we estimated time-resolved network-to-network connectivity across multiple temporal scales using the spatially constrained independent component analysis (CICA) via multi-objective optimization with reference (MOO-ICAR) using NeuroMark template and single-sideband modulation plus sliding-window Pearson correlation (SSB+SWPC), which captures rapid connectivity changes. This framework distinguished transient from persistent brain states through frame derivation, state clustering, and state-resolved mapping. We selected four PANSS items capturing distinct, clinically relevant manifestations of positive symptoms for the present analyses. Some of these symptoms may involve intrusive or preoccupying experiences, as suggested by previous literature, and may be associated with altered communication among large-scale functional networks and their temporal organization. To examine how functional connectivity patterns within distinct temporal states relate to clinical severity, we independently identified the shortest- and longest-dwell states—without reference to symptom severity—and evaluated their associations using label-permutation testing. The analyses identified symptom-associated patterns of state-specific functional connectivity across multiple temporal window lengths. Although interactions involving the middle occipital gyrus (MOG) and higher-order regions recurred across selected analyses, the specific connected regions and associated symptom dimensions differed between the primary and motion-restricted samples. Consequently, while these findings nominate MOG-involving visual–higher-order interactions as candidate substrates for further investigation, they do not establish a common mechanism across positive symptoms or demonstrate that connectivity reconfiguration dictates clinical expression. As intrusive thoughts in these patients were not directly assessed, their potential neural associations remain speculative and require independent validation.

## Introduction

The brain functions as a complex, interconnected ever-changing network with specific modes of operation, most notably daydreaming and task-oriented attention. Within this network, specific locations are distributed yet maintain continuous functional connections across the entire system. These connections are not static; instead, they shift over time, forming transient patterns of coupling and decoupling. This framework of time-varying functional dynamics allows the brain’s connectivity landscape to reorganize moment-to-moment, enabling different sub-networks to emerge, dissolve, or reconfigure as cognitive demands and internal states fluctuate [1]. This intricate architecture facilitates the integration of perception, cognition, and action, but it simultaneously introduces vulnerabilities. Schizophrenia is notoriously complex and heterogeneous, and its underlying neural mechanisms remain poorly understood. Psychotic disorders affect up to 0.29% of the population globally [2] and 1.2% in Europe [3]. While 2018 reports estimated the global prevalence of schizophrenia at 0.28% [4], more recent projections suggest a slightly higher rate of 0.62% [5], indicating a steady year-over-year increase, leading to severe functional impairment and a markedly reduced lifespan—typically 10 to 20 years shorter—imposing major medical and societal burdens [6]. Intrusive thoughts are unwanted, recurrent mental events that may manifest as images or impulses and abruptly enter an individual’s stream of consciousness, awareness, or ongoing activities [7, 8, 9]. These symptoms have been viewed as the product of a malfunctioning brain and therefore not amenable to intervention or worthy of study from a cognitive–clinical perspective [10]. Because the experience of thought is inherently subjective, a significant challenge in neuroscience is identifying objective neural correlates of these diverse, mental phenomena [11]. Intrusive mental experiences are a hallmark of schizophrenia spectrum disorders; these frequently manifest as positive psychotic symptoms—such as hallucinations and persecutory delusions—that are themselves inherently intrusive [10]. Intrusive experiences and positive psychotic symptoms may overlap in some phenomenological and cognitive features. However, hallucinations, delusions, and other positive symptoms are heterogeneous clinical phenomena and should not be treated as equivalent to unwanted or intrusive thoughts without direct assessment of the relevant subjective characteristics. Although these experiences can be ego-syntonic in schizophrenia, particularly when insight is reduced, they may also present as ego-dystonic meaning the patient views them as intrusive and inconsistent with the self and therefore typically experiences distress, guilt, or anxiety. Crucially, they occur alongside cognitive impairment that weakens the brain’s regulation of internal information; such that failures in cognitive control are thought to amplify these intrusions into full-blown symptoms [12, 13]. This may make managing these frequent thoughts difficult, as patients may be unable to effectively filter impulses, even after conditioning [9]. Paradoxically, attempts to suppress these heterogeneous symptoms can increase their frequency and severity [7, 10, 14, 15]. This failure of control may stem from impairment of hippocampal GABA, a key inhibitory neurotransmitter [16]. High and heterogeneous resting blood-oxygen-level-dependent (BOLD) signal variability [17], together with existing cognitive deficits, complicates the precise identification of pathological inhibitory-control circuits. Moreover, the limited predictive power of genetic factors (e.g., polygenic risk scores) explaining only a small proportion of risk [18] necessitates complementary approaches.

Resting-state functional magnetic resonance imaging (rsfMRI) maps the brain’s intrinsic functional architecture by measuring spontaneous, low-frequency fluctuations in the BOLD signal. This capacity to capture intrinsic activity makes rsfMRI uniquely suited for investigating schizophrenia, as many of the disorder’s hallmark cognitive deficits manifest as disruptions within these low-frequency bands. However, traditional static analyses often overlook the temporal nuances of network reconfiguration. This is a critical oversight, as the neural disruptions underlying schizophrenia are often transient and dynamic rather than constant, necessitating a time-varying approach to capture the brain’s fluctuating states. The default-mode network (DMN), often described as the brain’s core large-scale network, exhibits high activity during rest or internally focused states, such as daydreaming and self-reflection. Importantly, it typically deactivates during externally oriented, task-focused behavior [19]. Dopamine [20], a neurotransmitter essential for attention and executive functioning—processes primarily governed by the central executive network (CEN)—exerts a significant influence on the medial prefrontal cortex (mPFC), a key hub within the DMN. Reduced dopamine signaling may impair normal task-related modulation of DMN activity, thereby dysregulating interactions between the DMN and the CEN and manifesting as an abnormally high level of synchronous activity between the two systems. By contrast, in healthy individuals, DMN and CEN activity typically shows an antagonistic pattern, with relative suppression of one network during dominance of the other, depending on cognitive state. In schizophrenia, reduced anti-correlations between the DMN and task-positive networks (CEN; sometimes referred to as the cognitive-control network) are associated with a higher proneness to hallucinations [21]. Furthermore, the development of hallucinations is also intrinsically linked to source monitoring failure—a fundamental cognitive problem in schizophrenia—where the subject’s inner speech is falsely attributed to an external source [8, 22, 23]. This cognitive deficit is supported by the core neurobiological hypothesis that poor interaction between the DMN and the salience network (SN) underlies the development of these symptoms [11, 24]. Delusions—firmly held beliefs maintained despite substantial counterevidence—are a prominent form of psychotic-like experiences (PLEs) investigated in dynamic functional connectivity studies of early psychosis and other conditions. Findings suggest that PLEs, which may share certain phenomenological features with unwanted intrusive thoughts [10], are associated with reduced brain-state transitions and specific striatal–cortical connectivity reconfigurations [25]. This finding is consistent with theories that altered network dynamics—particularly disrupted gamma rhythms in specific regions [26]—may contribute to the cognitive deficits underlying the misattribution of internally generated content [27]. Despite their frequent co-occurrence, hallucinations and delusions do not necessarily reflect a uniform pathophysiology; rather, they may represent distinct clinical expressions of altered large-scale network dynamics arising from partially overlapping but symptom-specific neural circuitry [28, 29, 30]. This organization is supported by Li et al. [31], who linked positive symptoms to disrupted visual–control integration and cortical midline function, as well as by connectome-based evidence implicating interactions among the DMN, CEN, visual, and sensorimotor systems in delusion-related processing [32]. Additionally, the SN is a modulating system situated in an important cluster of nodes; it mediates shifts between the DMN and the CEN, thus determining the dominant state of cerebral activity [33]. It orchestrates shifts in attention between the internal world of thought (managed by the DMN) and external demands that require cognitive control (overseen by the CEN). This system, however, appears to malfunction in individuals with schizophrenia. Greater motivation and attentional engagement promote the regulation of spontaneous thought, channeling it into deliberate cognition via CEN dominance over the SN and DMN. In most psychiatric conditions, including schizophrenia, this hierarchy is impaired, with altered SN-mediated modulation of transitions between networks and contributing to aberrant intrusions of spontaneous mentation. The model proposed by Kalivas et al. [34] suggests that the phenomena of intrusive thoughts arise from impaired network switching, particularly disruptions between DMN- and SN-driven spontaneous mentation and CEN-mediated deliberate control. Empirical findings across schizophrenia and related spectra support this view, showing that altered DMN connectivity consistently correlates with PLEs. Makhdoum et al. [35] report hippocampal–DMN dysconnectivity, while Zouraraki et al. [36] identify related DMN abnormalities across the psychosis continuum. The superior temporal gyrus–precuneus hyperconnectivity observed by Zaykova et al. [37] further suggests a mechanism through which internally generated voices may be misinterpreted as self-relevant. Additionally, aberrant temporal–subcortical connectivity disrupts auditory filtering, causing internal verbal activity to be tagged as external input [37]. Simultaneously, weakened CEN control evidenced by missing hippocampal–frontoparietal links [35] and abnormal frontal activation patterns [36] which may reflect reduced top-down suppression, potentially allowing internally generated mentation to become more salient [34]. Together, these findings support the triple network model large-scale brain function is organized around three core networks: DMN, SN, and CEN—initially proposed by Menon, V. [38]—and suggest that PLEs reflect a shared underlying network dysfunction. Abasova et al.[39] show that a failure in meta-cognition and self-monitoring, altering the interpretation of internal mental events, may be related to the formation of hallucinations and delusions. The empirical data also indicate that maladaptive meta-cognitive beliefs—referred to as thinking about its own thinking—and lack of attentional regulation are also linked to the severity of these symptoms supporting the misattribution model of intrusive thoughts [40].

Although positive psychotic symptoms—such as hallucinations (P3), delusions (P1), suspiciousness (P6), and unusual thought content (G9)—may share neural substrates with intrusive experiences [41, 42], clinical ratings do not directly quantify intrusiveness or source attribution. Here, we leveraged time-varying functional network connectivity (dFNC) and recurring brain-state analyses to identify symptom-associated dynome as candidate biomarker features. By evaluating state-specific network dynamics across sliding temporal windows and distinct dwell-time properties, we mapped the neural correlates of positive symptom severity, establishing a theoretical framework to generate hypotheses regarding their potential shared neurobiology. In this context, a key question was brought up: **How do positive symptoms relate to large-scale network connectivity across temporal scales and brain state persistence?** We specifically isolated the shortest-lived (transient) and longest-dwelling (persistent) states to capture the full temporal spectrum of brain dynamics—ranging from transient flexibility to sustained persistence. Rather than evaluating an arbitrary intermediate state, examining these polar extremes allowed us to directly test whether positive symptom dimensions are linked to fleeting network reconfigurations or sustained, rigid connectivity patterns. To identify transient and persistent group states at each temporal scale, we first decomposed the data into independent components (ICs) using a NeuroMark-informed CICA approach. Second, we applied a robust sliding-window approach to these ICs to extract temporal frames, followed by unsupervised learning to assign a state label to each frame. For each participant, we selected the frames corresponding to the two most extreme states, partitioned them into two state-specific groups, and computed the edge-wise median across frames within each group, yielding a state-specific connectivity profile for each extreme state. Within each group, we assessed the association between symptom scores and median connectivity separately for each edge. We finally randomly permuted scores to assess whether the observed associations exceeded chance expectations and conducted head-motion sensitivity analyses.

## Results

### Identification and characterization of dFNC states

The NeuroMark-driven seven-domain architecture revealed distinct patterns of connectivity strength, spectral variability, and frequency organization. The functional network connectivity (FNC) correlations among 53 components, averaged across subjects, showed strong positive within-network coupling, particularly within the visual (VI) and somatosensory (SM) domains. The VI domain also exhibited comparatively low between-subject spectral variability, consistent with a relatively coherent and stable intrinsic organization (Figure 1a–b). In contrast, the cognitive–control (CC) domain showed pronounced spectral heterogeneity, indicating substantial inter-individual variation rather than a uniform temporal-frequency profile. The center of mass (CoM), denoting the spectrum’s frequency-weighted mean, further indicated that frequency organization was component-specific. Within the analyzed BOLD low-frequency range (0.01–0.15 Hz), the subcortical domain (SC) tended toward higher CoM values (0.045–0.05 Hz), whereas the superior parietal lobule (SPL) and postcentral gyrus (PoCG) within the somatosensory domain (ICs 15–16), together with the precuneus and posterior cingulate cortex (PCC) within the default mode network (ICs 48–49), showed conspicuously lower CoM values (0.039–0.042 Hz) across multiple network partners, indicating a relatively greater weighting toward slower fluctuations (Figure 1c).

**Figure 1.**
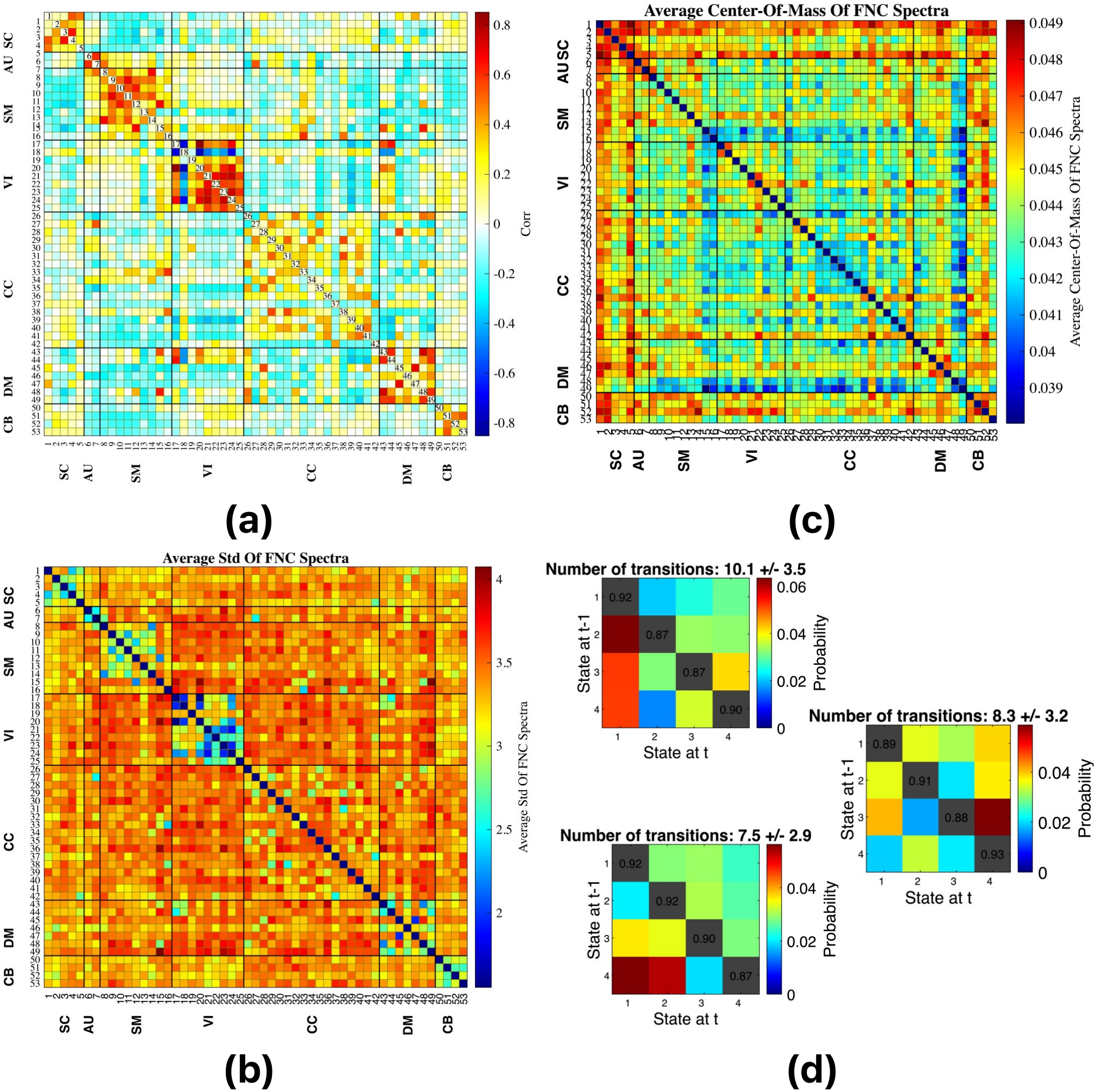
FNC oscillation metrics and state transitions. The CICA-derived network architecture shows an overall modular, block-diagonal organization, with the executive-control showing comparatively greater cross-network mixing and spectral heterogeneity. (a) Group-averaged functional network connectivity. (b) FNC spectral variability, quantified as the mean standard deviation across temporal windows within subjects and subsequently averaged across connections and subjects. (c) Mean center of mass of the FNC spectra across connections. The low variability within the VI block and the distinct low-CoM profiles of SM ICs 15–16 and DMN ICs 48–49 highlight differences in the temporal stability and frequency organization of network interactions. (d): State persistence remained high (0.87–0.93), while transitions decreased with increasing window length (top to bottom), suggesting greater apparent state persistence at longer temporal scales, partly due to the longer windows averaging over faster fluctuations.

Thus, the network architecture comprised strongly coherent subsystems (VI and SM), heterogeneous CC connectivity, and specific SM and DMN components with broadly slower spectral coupling, providing a frequency-dependent reference for interpreting subsequent reconfigurations and symptom-associated states. Sliding-window lengths ranging from 20 to 30 TRs were evaluated. This procedure yielded subject-specific windowed connectivity matrices of varying lengths, ranging from 118 frames (windows) for the 30-TR window size to 128 frames for the 20-TR window size, with each matrix comprising 1,378 unique edges corresponding to the upper-triangular elements of the 53 × 53 connectivity matrix. Accordingly, the total number of windows across temporal scales ranged from 9,794 (for the 30-TR) to 10,624 (for the 20-TR) in the primary analysis (*n* × *n*_*w*_, where *n* = 83 and *n*_*w*_∈ {118,…, 128}). In the sensitivity analysis including 44 participants, these extreme window lengths yielded 5,192 and 5,632 windows. These frames were assigned a cluster label following K-means clustering. Recurring group-level state labels were arbitrary across window lengths because changes in the data structure and clustering boundaries could alter the assignment of state indices, despite the emergence of similar connectivity patterns across temporal scales. Thus, *StateX* at one window length could correspond to *StateY* at another. As shown in Figure 4 in the Supplementary Data, the dominant states exhibited broadly similar connectivity patterns across window lengths, with comparable similarities also observed among the most transient states. For example, the panel corresponding to the 22-TR window length illustrates this distinction: States 1 and 4, accounting for 35% and 18% of functional occupancy, respectively, are the longest- and shortest-dwell connectivity states. The connectivity pattern of State 1 was statistically similar to that of State 4 at 26 TRs and State 3 at 29 TRs, with analogous correspondences observed across the remaining states and temporal scales. Additionally, the overall number of transitions between states tended to decrease, from 10 ± 3.5 to 7.5 ± 2.9, with increasing window length as shown in the transition matrices in Figure 1d. Dark shading indicates the most frequent transitions, including State 2 → State 1 in panel (a), and State 3 → State 4 and State 4 → State 1,2 in the other panels.

### Statistical associations between connectivity and symptoms

Primary analysis across sliding temporal windows revealed state-specific dynamic connectomes tied to positive symptom severity across five major systems: cognitive-control (CC), subcortical (SC), visual (VI), somatosensory (SM), and default-mode networks. At the domain level, delusional severity (P1) inversely correlated with CC–SC and CC–VI functional coupling at shorter-to-intermediate window lengths, whereas persecution severity (P6) was consistently positively associated with CC–SM connectivity across temporal scales. At longer window lengths (26–30 TRs), unusual thought content (G9) was positively associated with SM–DM connectivity. Edge-level findings further refined this macro-level architecture, demonstrating that these domain-level associations were anchored in recurring interactions spanning prefrontal executive, parietal, default-mode, visual, cerebellar, and subcortical nodes. In the primary full-sample analysis (n=83), prefrontal hubs involving the middle frontal gyrus (MiFG; IC 41) and inferior frontal gyrus (IFG; IC 40) were implicated in several symptom-associated connectivity patterns across window lengths (Figure 2, top panel). Specifically, greater delusional severity was associated with reduced state-specific connectivity between the middle frontal gyrus and both the caudate (MiFG–Caudate; IC 41–IC 4; 21–23 TRs; peak *ρ* = −0.493) and MOG (MiFG–MOG; IC 41–IC 18; 21–26 TRs; peak *ρ* = −0.473). Conversely, higher persecution severity was positively correlated with IFG–SPL connectivity (IC 40–IC 12; 20–22, 25, and 29 TRs; peak *ρ* = +0.480), whereas unusual thought content tracked positive somatosensory–default mode interactions (PoCG–ACC; IC 8–IC 45; 26–30 TRs; peak *ρ* = +0.456). Crucially, these association signs reflect statistical relationships between clinical severity and estimated functional coupling—not intrinsic excitation/inhibition, directional top-down control, or distinct cognitive mechanisms. Finally, sensitivity analyses excluding high-motion participants altered the profile of statistically significant symptom–connectivity associations relative to the full sample. Several associations observed in the full sample were not retained, whereas other symptom-associated edges emerged in the restricted sample. These differences indicated that the identified edge-level associations were sensitive to participant inclusion and required further replication. Although primary full-sample connections, such as MiFG–Caudate and IFG–SPL, did not survive motion gating, the sensitivity analysis revealed additional symptom-associated connectivity patterns for HB and a different connectivity pattern for UTC (Figure 2, bottom panel). For HB, the analysis at 27 TRs revealed two opposing edge–symptom associations: a strong positive association involving the cognitive-control–visual connection (superior medial frontal gyrus [SMFG]–MOG; IC 28–IC 18; (*ρ* = +0.637) and an inverse association involving the cerebellar–temporal connection (Cerebellum–MTG; IC 50–IC 25; (*ρ* = −0.605). Notably, UTC showed an inverse MOG–L-IPL association (left inferior parietal lobule; IC 18–IC 38) across two window lengths, 20 and 21 TRs, with a peak correlation of (*ρ* = −0.674). Validating these results, the empirical significance of all shown edges reached the minimum resolvable p-value in the 40,000-iteration label–permutation space (*p*_*empirical*_ ≈ 2.5 × 10^−5^) before the false discovery rate (FDR) correction, indicating that these robust symptom associations remain significant post–correction. Importantly, both analytical pipelines converged on the recurrent, dual-mode engagement of MOG (IC 18) in CC–VI interactions across transient and persistent states—confirming that communication across this sensory–cognitive interface was not simply an artifact of higher-motion participants. While MOG functionally paired with the prefrontal MiFG in the full sample, sensitivity filtering shifted MOG coupling to alternate executive-control nodes, including the L-IPL and SMFG.

**Figure 2.**
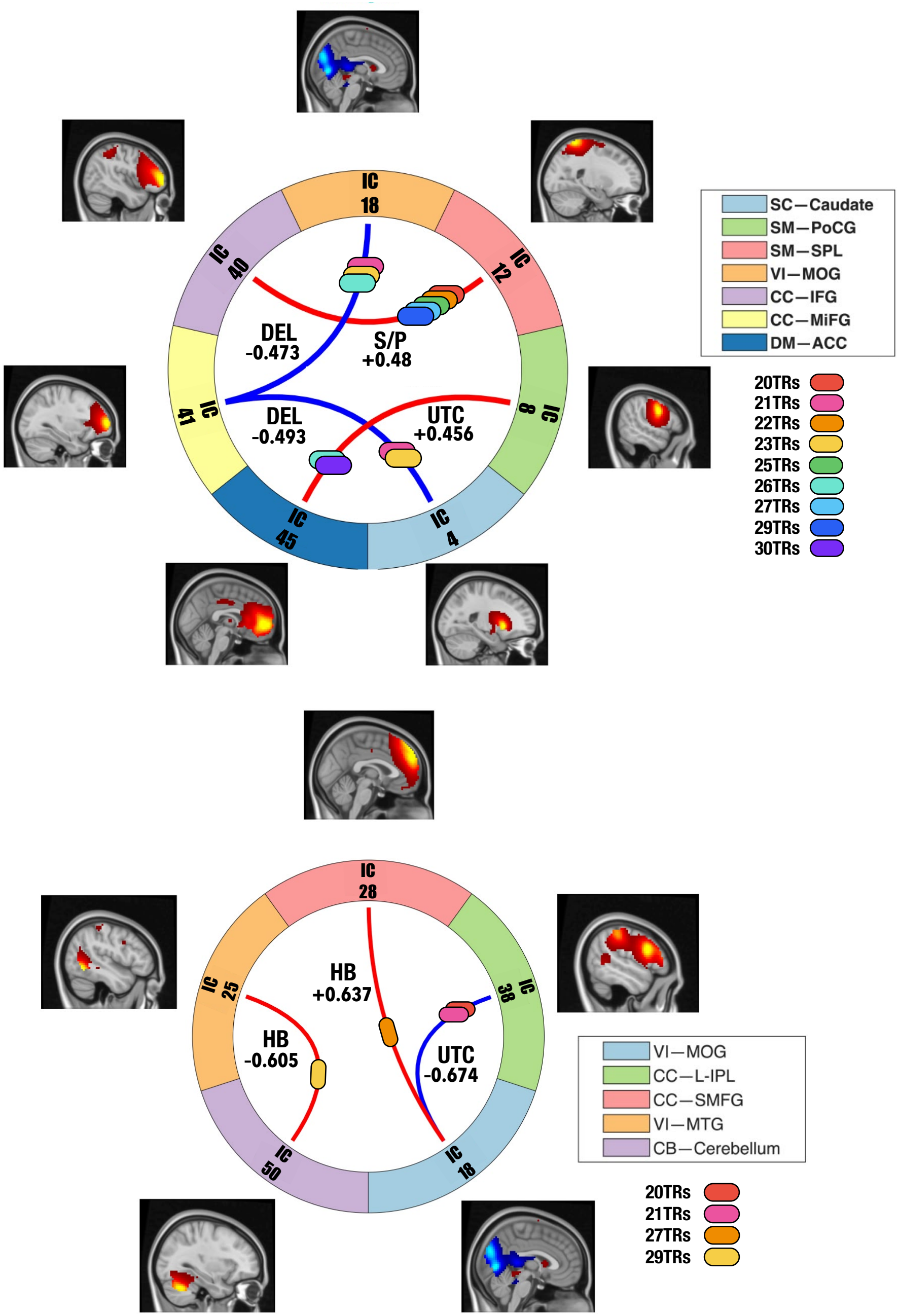
Connectogram of state-specific functional connectivity associations with symptom dimensions across temporal scales. Different colors distinguish functional nodes (ICs), while red and blue curves indicate persistent and transient states, respectively. Colored oval symbols on the edges indicate specific sliding–window lengths ranging from 20 to 30 TRs. Edge labels indicate the associated symptom (HB: hallucinations, DEL: delusions, SP: persecution, UTC: unusual thought content) and Spearman’s correlation coefficient (*ρ*). The top panel illustrates connectivity across domain interfaces in relation to severity across temporal scales prior to subject exclusion based on the mean frame-wise displacement criterion (≥0.5*mm*), whereas the bottom panel shows the corresponding patterns after filtering (*n* = 44 retained). The motion-sensitivity analysis further supports the partial robustness of the occipital-centered visual–higher-order interface at the macroscale network-organization level, as illustrated by IC pairs 18–28 and 18–41. However, this consistency was not uniformly maintained at the individual-edge or symptom-association levels. The spatial map of this interface is shown in Figure 3. Both the SMFG and MiFG interfaces (ICs 28 and 41) are located within the frontal lobe, representing medial and lateral frontal regions, respectively. The superior frontal sulcus separates two regions, although the exact boundaries vary across individuals [43].

**Figure 3.**
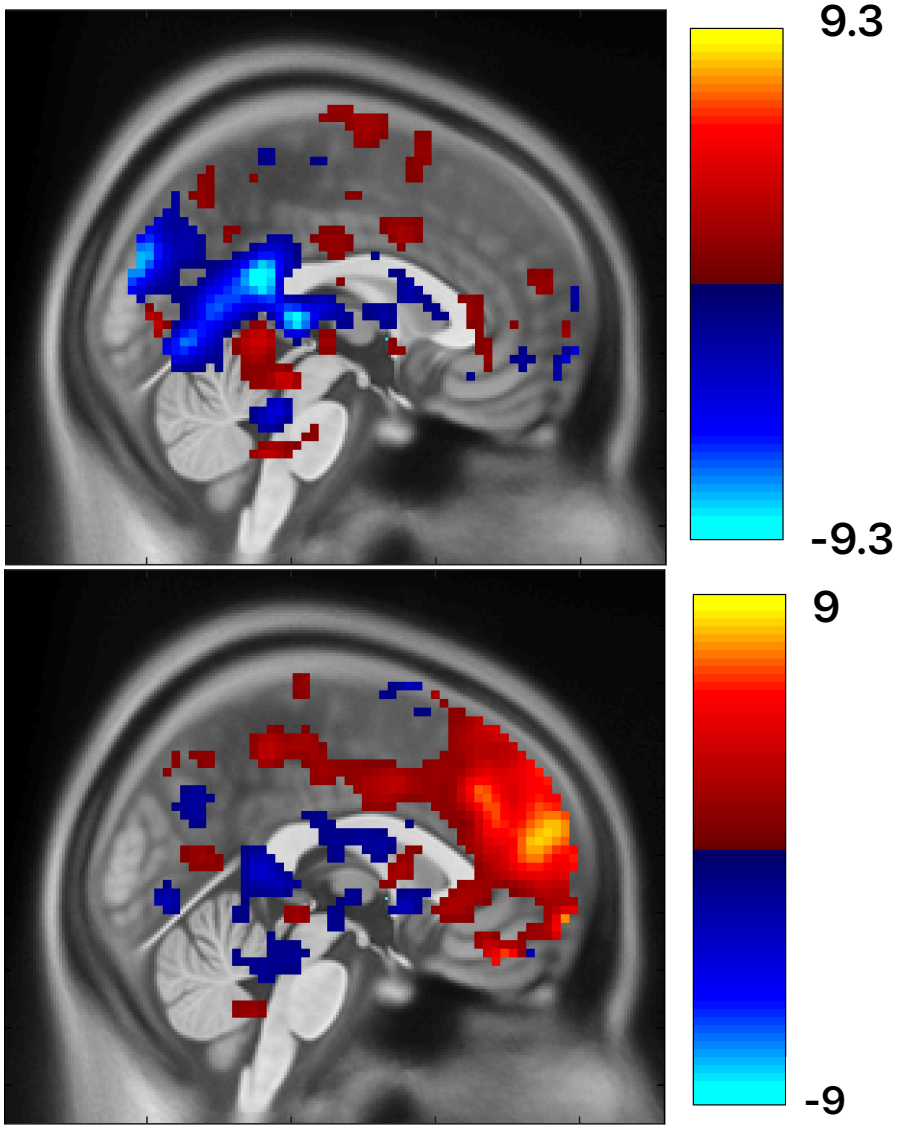
Spatial maps of occipital and frontal independent components generated using the GIFT toolbox. Sagittal views show the spatial distribution of the occipital (top) and frontal (bottom) components, with corresponding color scales displayed on the right.

**Figure 4.**
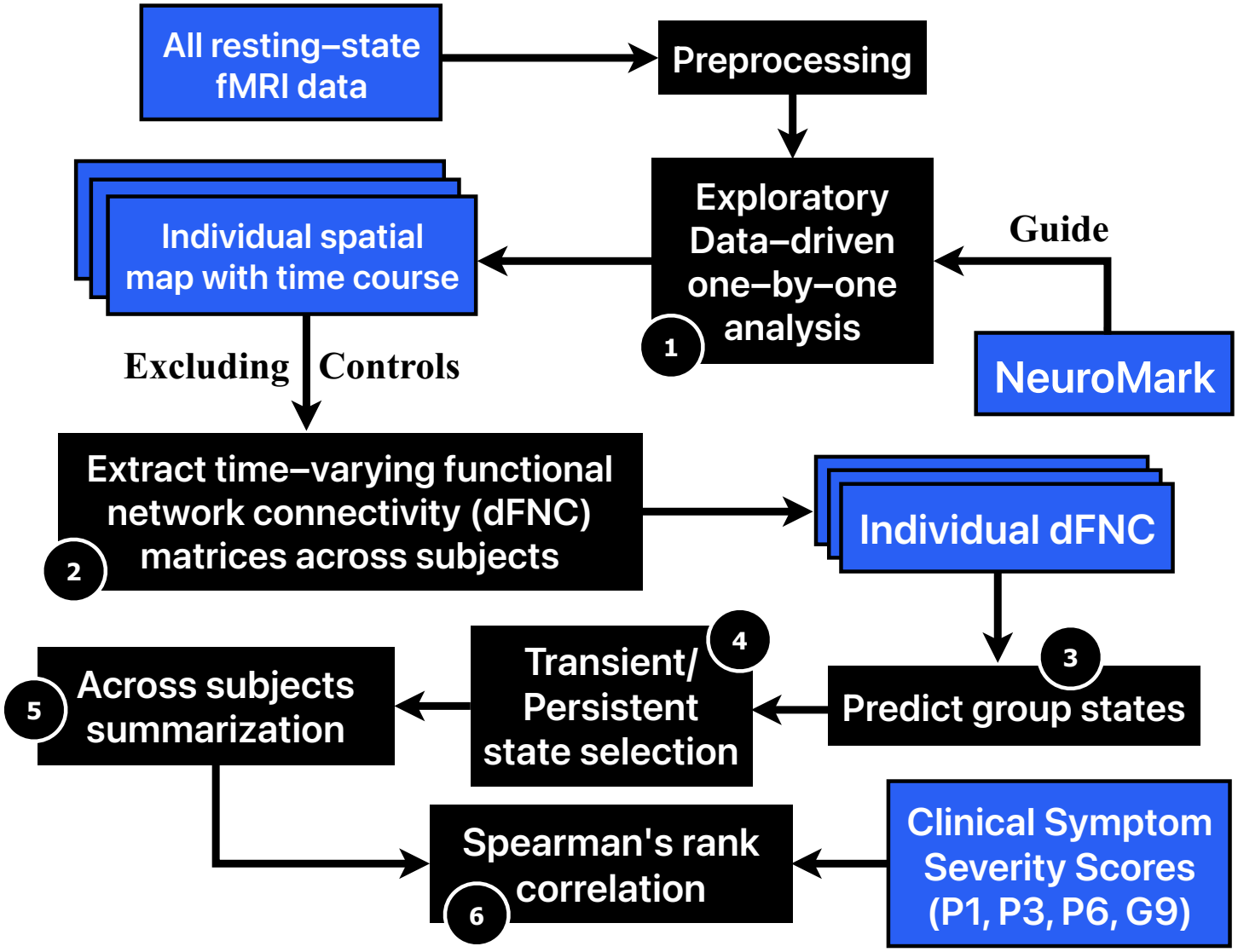
The overall data workflow of the proposed schema involves six steps. The first two steps involve data-driven methods resulting in the generation of frames (dFNC window sequences) across subjects [Supplementary Data (PDF), Figures 1 to 2]. The NeuroMark-informed method was applied in Step 1 to generate a highly spatially independent source estimate from the data. Here, a component represents a spatially distributed functional network. In Step 1, all 53 extracted components were retained as whole-brain spatial maps for subsequent analysis in Step 2. Controls were included in Step 1 for better template-source matching, but were excluded from subsequent analysis. The subjects were processed individually [60], with the Step 2 step size set to 1 TR, although this parameter is typically set to 1–2 TRs, while the window length varied from 40 to 60 s, and the entire pipeline was repeated 11 times using different window lengths. Step 3 involves clustering the windowed connectivity matrices to assign group-level state labels to individual windows, followed by pooling the windows into two maximally differentiated state groups corresponding to opposing states, which are designated as the representative transient and persistent states, respectively. Median edge connectivity is then calculated within each group across subjects, yielding two 83 × 1378 matrices for subsequent correlation analysis. For the motion-sensitivity analysis, 39 subjects were excluded, and the entire pipeline was rerun from Step 1 using the remaining 44 participants, without controls.

Across both analyses, the MOG consistently served as a dynamic interface between visual processing and higher-order cognitive evaluation, reflecting a convergent component-level feature despite shifts in underlying edge topology and associated symptoms. These results established neither a shared neurobiological mechanism nor a causal link between brain-state reconfigurations and clinical expression. Independent validation is essential to confirm whether these associations reflect a reproducible network biomarker of positive symptom severity.

## Discussion

In this resting-state fMRI study, we investigated the temporal organization and state-dependent reconfigurations of large-scale brain networks across varying temporal scales in individuals with schizophrenia spectrum disorders. By integrating NeuroMark-constrained ICA with SSB+SWPC and non-parametric label-permutation testing, we identified recurrent transient and persistent dFNC states associated with positive psychotic symptom dimensions. Rather than reflecting static, localized dysconnectivity, our findings demonstrate that symptom expressions are tied to distributed, dynamic reconfigurations across temporal scales, anchored by an occipital-frontal sensory-cognitive interface.

### Multidimensional positive symptoms as clinical context

A central objective of this work was to evaluate whether dynamic brain-state reconfigurations track distinct positive symptom dimensions (P1, P3, P6, G9). While cognitive models frequently conceptualize hallucinations and delusions as clinical manifestations of impaired intrusive thought regulation and attenuated cognitive control, it is essential to distinguish between subjective cognitive processes and observable clinical ratings. Standard clinical instruments such as the PANSS capture generalized, trait-like symptom severity aggregated over days to weeks, whereas sliding-window dFNC metrics measure transient, low-frequency BOLD fluctuations occurring on a scale of seconds to minutes. Consequently, our findings should not be interpreted as a direct readout of real-time subjective “intrusive experiences” or moment-to-moment thought intrusions. Rather, the findings describe scale-dependent associations between clinical symptom severity and estimated resting-state connectivity patterns. They do not establish whether these patterns represent vulnerability, consequences of illness, compensatory processes, or correlates of other clinical characteristics.

### Robustness, head–motion, and network stability

Methodological integrity in time-varying resting-state fMRI requires rigorous evaluation of head-motion artifacts, which are known to correlate with illness severity, cognitive impairment, and medication side effects in schizophrenia. When applying a standard motion-restricted threshold (n=44, mean Framewise Displacement ≥0.5*mm*), we observed a notable shift in individual edge-level associations compared to the full cohort (n=83). Specifically, baseline connections such as MiFG–Caudate and IFG–SPL did not survive quality control, whereas distinct circuits—such as MOG–SMFG for HB and MOG–L-IPL for UTC—emerged as significant. Rather than interpreting these newly emergent connections as novel discoveries, this topological shift underscores the sensitivity of dynamic connectivity estimates to motion-induced signal fluctuations. Significantly, across both full and motion-filtered samples, the involvement of MOG within CC–VI axis remained resilient. Within the visual domain, the MOG exhibited an intermediate center-of-mass frequency alongside low spectral variability (Figure 1), underscoring its role as a scale-invariant sensory-cognitive interface. While fine-scale edge associations should be interpreted with caution due to motion sensitivity, these findings tentatively highlight macro-scale CC–VI network reconfigurations as a potential feature associated with positive symptom severity, pending independent replication.

### Caveats in phenomenological and mechanistic inferences

In mapping observed dFNC profiles onto clinical dimensions, caution is required to avoid the fallacy of reverse inference. Because resting-state fMRI measures unconstrained, intrinsic neural fluctuations while subjects lie passively at rest, observed connectivity patterns cannot definitively confirm specific, real-time cognitive operations (e.g., active narrative generation, subjective perceptual gating failures, or somatic monitoring). Mechanistically, the inverse associations between symptom severity and connectivity involving prefrontal executive-control regions (MiFG, SMFG) and visual-processing hubs (MOG, MTG) during transient states may be consistent with altered top-down evaluation of intrinsic sensory representations, although this interpretation remains hypothetical. Similarly, persistent positive coupling within executive-parietal circuits could theoretically reflect an altered balance in top-down spatial or environmental attentional allocation. However, these observational, resting-state correlations represent candidate neurobiological mechanisms that require future experimental validation via task-based paradigms, experience-sampling methodologies, or causal perturbation models.

### Impact of pharmacological exposure and antipsychotic load

A major consideration in neuroimaging studies of schizophrenia is the confounding effect of antipsychotic treatment. In our sample, 61 of the 83 participants were receiving antipsychotic treatment, displaying a wide range of medication burden with a heavily right-skewed distribution. Antipsychotic agents, particularly dopamine *D*_2_ and serotonin 5 − *HT*_2*A*_ receptor antagonists, exert profound effects on striatal-cortical loops, prefrontal executive dynamics, and global brain state transitions [44]. Given that high medication exposure may influence both clinical severity and dynamic state stability, medication burden represents a potential driver of observed connectivity profiles. Although non-parametric permutation testing confirmed that symptom-connectivity associations exceeded chance expectations, future prospective studies with larger, drug-naive, or minimally medicated cohorts are necessary to fully disentangle illness-intrinsic dynamic dysconnectivity from pharmacological modulation.

### Diagnostic heterogeneity, methodological limitations, and proposals for future work

Given the small number of participants with schizoaffective disorder (n=9 full sample; n=4 motion-filtered sample), our study was insufficiently powered to conduct a dedicated subgroup comparison. Although schizoaffective disorder shares core positive-symptom features with schizophrenia, co-occurring mood symptoms may introduce additional sources of variance in chronnectome organization. Future research incorporating larger, well-powered cohorts will be necessary to perform stratified subgroup analyses across schizophrenia and schizoaffective phenotypes. Additionally, employing longitudinal frameworks will clarify whether these edge-level network alterations reflect primary drivers of positive symptoms or secondary features of chronic illness. To further understand why the identified circuits fail to interact appropriately “behind the scenes” in disorders such as schizophrenia, approaches such as dynamic functional connectivity (dFC) random-walk framework [45] may provide complementary insight. While state-based dFNC clustering offers an interpretable summary of recurring connectivity patterns, it is sensitive to modeling choices (e.g., number of clusters, initialization, window length) that influence the resulting partition. Alternative frameworks – including FCU-based analyses [46] and edge-centric or random-walk approaches [45, 47] – are likewise parameter-dependent, but emphasize more continuous representations of network evolution that may capture subtler changes in interaction structure. In this context, structured low-dimensional representations, such as ICA-based [48] or meta-state approaches [49], capture continuous dynamics within an interpretable component space, providing a complementary perspective to both discrete state models and higher-dimensional edge-centric formulations (cf. unifying framework here [50]). In future work, we aim to shift our focus from pure state clustering to applying methodologies such as those above to provide subtle features.

## Materials and methods

### MRI acquisition

A total of 172 fMRI (BOLD) scans from 172 participants—83 patients and 89 healthy controls—were obtained from the publicly available MRI dataset, and retrieved from the COINS platform (https://coins.trendscenter.org). The data query was refined using the workspace filters (MR, Assessments, Studies, and Subjects), as shown in Supplementary Video 1. The data included both structural and functional images, belonging to two sub-studies— COBRE and BrainGluSchi—that were acquired to investigate brain metabolism in patients with a diagnosis of schizophrenia and schizoaffective disorder. We used the resting-state fMRI data from the `RSTpre_V01_R01` scan. The medicated participants, aged 19 to 65 and from various racial and ethnic groups, rested with their eyes open and focused on a fixation cross, as reported. Since the dataset included individuals with schizoaffective disorder, it was valuable for our analysis because this condition shares the core psychotic symptoms of schizophrenia; it is plausible that a comparable manifestation of intrusive symptoms could arise [51, 52]. The data were originally acquired on a 3T Siemens Magnetom TrioTim syngo MR B17 scanner using the following parameters: 150 time points, 33 slices, repetition time (TR) = 2000 ms, echo time (TE) = 29 ms, field of view (FOV) = 240 mm (100% phase), fast gradient mode, echo spacing = 0.53 ms, base resolution = 64, and voxel size = 3.8 × 3.8 × 3.5 mm. Additional details, including data dictionary, scanning parameters, and clinical rating description, were provided in Supplementary Data (data).

### Clinical profile

Of the 83 patients enrolled in this study, 74 were diagnosed with schizophrenia and the remaining 9 had schizoaffective disorder. This proportion was adjusted to 40 and 4, respectively, for the motion sensitivity analysis. Additionally, 61 participants had a record of antipsychotic use; of these, five had schizoaffective disorder, only one of whom remained after head-motion exclusion. We used the dose-conversion scales detailed below because medication usage was highly variable across patients. Dosing frequencies were also verified to account for variations in the extent of patient medication consumption. Among the 61 medicated patients, the mean daily olanzapine-equivalent dose was 76.64 ± 195.36 mg/day, with a median of 10.80 mg/day (interquartile range [IQR]: 6.66–30.00). The corresponding chlorpromazine (CPZ)-equivalent dose had a mean of 775.71 ± 745.88 mg/day and a median of 600 mg/day (IQR: 240–1,200). Both dose distributions showed substantial interindividual variability, with means considerably exceeding medians, reflecting the influence of high-dose observations and notable outliers. For both measures, the means substantially exceeded the medians, indicating right-skewed distributions and considerable inter-individual variability, with particularly pronounced dispersion in Olanzapine-equivalent doses. These statistics suggest that a subset of participants had substantially higher estimated antipsychotic exposure than the remainder of the sample. Accordingly, medians and IQRs provide a more representative description of typical exposure than means and standard deviations alone. The two equivalence measures represent alternative scales for quantifying antipsychotic burden rather than distinct medication groups.

### Setup

All tests were conducted on a MacBook equipped with an Apple M4 Pro chip, 24 GB of RAM, and a 512-GB SSD DISK, running macOS Sequoia (2025, updated). SPM12 (https://www.fil.ion.ucl.ac.uk/spm/software/spm12/) and the Group ICA/IVA of fMRI Toolbox (GIFT) v4.0.6.0 (https://github.com/trendscenter/gift) MATLAB (R2024b) were used for preprocessing and data-driven biomarker development, respectively. The complete code is provided in the Supplementary Data (code).

### Data preprocessing

All data were preprocessed using a five-step pipeline: Reorientation, Realignment, Slice-Timing Correction, Normalization, and Smoothing. Reorientation was performed using the SPM12 T1 anatomical template (`Single_subj_T1.nii`) to ensure accurate spatial alignment. Volumes were realigned to the mean EPI image [53] in SPM12 using a two-pass motion correction procedure (quality = 0.9, separation = 4 mm, FWHM = 5 mm, B-spline interpolation, no wrapping). The first three BOLD volumes were discarded to allow for signal equilibration, leaving 147 time points for analysis. Head motion was then assessed using Framewise Displacement (FD) [54], and individual volumes affected by excessive motion were excluded. All participants were retained in the primary analysis because sufficient data remained for functional connectivity analysis. FD differed significantly between patients and healthy controls (p = 0.00041), and the motion-restricted sensitivity analysis revealed partial overlap in the findings. Despiking was performed separately to mitigate transient spikes in the BOLD signal. Slice-timing correction was applied using slice 12 as the reference (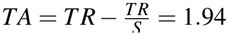, where *TR* = 2 s and *S* = 33). Functional images were normalized to the canonical MNI T1-weighted template (`avg152T1.nii`) using nonlinear transformation, with an isotropic voxel size of 3 mm. Spatial smoothing was applied using an 8 mm FWHM Gaussian kernel. Data quality was verified by assessing head motion, spatial normalization accuracy, temporal alignment, artifact removal, and signal stability to ensure reliable downstream analysis.

### Data-driven analysis

The `Default&icv` was used as a mask file in the CICA analysis. Voxel time series were also scaled using *z-score* to normalize variance across voxels, ensuring that all voxels contribute equally in subsequent variance-based analyses. The algorithm was configured as follows: the number of outer optimization loops was set to 10, defining the maximum number of iterations for updating the unmixing matrix and enforcing constraints. A convergence threshold of 0.08 was used as the stopping criterion, and the regularization parameters were set to *ρ* = 0.01, *µ* = 10.8, and *γ* = 0.02 to control the balance between the independence objective and constraint enforcement. Additionally, a numerical tolerance of *ε* = 1.0 × 10^−4^ was applied to ensure numerical stability and reliable convergence of the algorithm. Subsequently, we selected the SSB+SWPC parameters according to established practices that vary by temporal scale (window size ranging 20 to 30 TRs). Specifically, we applied a modulation frequency of 0.015 Hz, which is fixed in the GIFT toolbox. To estimate time-varying connectivity, we used a Gaussian-tapered sliding window with a fixed shape parameter (*α* = 3) advancing in steps of 1 TR (2 seconds), alongside a cubic detrending polynomial order of 3 to remove residual low-frequency trends, and a bandpass filter cutoff of 0.01–0.15 Hz to preserve physiologically meaningful fluctuations while reducing high-frequency noise and very low-frequency drifts; additionally, we enabled time-course despiking to reduce the impact of transient motion- or scanner-related artifacts and removed the subject-specific temporal mean. This dFNC configuration was applied uniformly across all 22 analyses, which comprised 11 primary analyses and 11 motion-sensitivity analyses corresponding to the window-size range of 20 to 30 TRs. For each subject, the mean FNC across time was removed to reduce inter-subject bias.

### Approach

The data-driven pipeline comprised several steps (Figure 4). We used spatially constrained ICA through the MOO-ICAR algorithm [55], using the NeuroMark as spatial prior [56] to guide component estimation. For each subject *i*, the preprocessed resting-state fMRI data were represented by 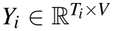, where *T*_*i*_ and *V* denote the number of time points and voxels, respectively. The `NeuroMark_fMRI_1.0` template comprises 53 independent components organized into seven functional domains: subcortical (5 ICs), auditory (2 ICs), somatosensory or sensorimotor (9 ICs), visual (9 ICs), cognitive-control (17 ICs), default-mode (7 ICs), and cerebellar (4 ICs). These reference maps guide the estimation of individualized spatial components while maintaining correspondence across subjects. MOO-ICAR optimizes component independence and spatial correspondence rather than directly projecting the observed data onto fixed templates. The resulting subject-specific decomposition can be represented schematically as

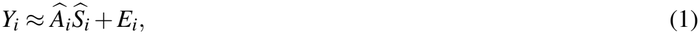

where 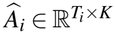 contains the estimated component time courses, 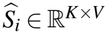 contains the corresponding subject-specific spatial maps, *K* = 53 is the number of components retained for analysis, and 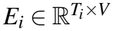 represents the residuals. This factorization summarizes the data reconstruction and is not the MOO-ICAR optimization objective itself. Although MOO-ICAR estimates individualized spatial maps, only the corresponding component time courses were carried forward to the subsequent dFNC analysis; the spatial maps were not directly used as downstream features. The spatial distributions and peak coordinates of the template components are provided in the Supplementary Data (`template`). Following component estimation, controls were excluded from the patient-focused analyses. For each patient, the time-resolved dFNC matrices were generated employing a robust time–varying functional connectivity approach; the time-resolved dynamic functional network connectivity (dFNC) was estimated using SSB+SWPC following Faghiri et al. [57, 58]. Unlike conventional sliding-window Pearson correlation (SWPC), SSB+SWPC preserves low-frequency information within shorter windows, enhancing sensitivity to temporal changes and ensuring a more reliable dFNC characterization [59]. This approach shifts the frequency content of BOLD time series before applying SWPC, enabling the use of shorter sliding windows while retaining relevant low-frequency information. Specifically, the component time courses were first modulated to mitigate the loss of low-frequency information associated with short sliding windows. Pairwise Pearson correlations were then computed between the modulated component time courses within successive sliding windows. This procedure yielded a sequence of 53 × 53 dFNC matrices for each patient across successive sliding windows. Each symmetric matrix contains 1,378 unique off-diagonal component-pair connections. Let *a*_*ip*_(*t*) denote the estimated time course of component *p* for subject *i*, and let 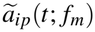 denote its single-sideband-modulated counterpart:

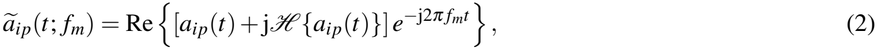

where *H* {·} denotes the Hilbert transform, *f*_*m*_ is the modulation frequency, and 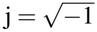. The same modulation frequency was applied to all component time series, and the resulting modulated signals are denoted as 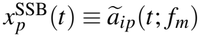. For each pair of components *p* and *q*, time-resolved functional connectivity was subsequently estimated using Pearson correlation within a sliding window of *W* samples. At window position *w*, the connectivity coefficient between components *p* and *q* (*p, q* ∈ {1,…, 53}) is given by:

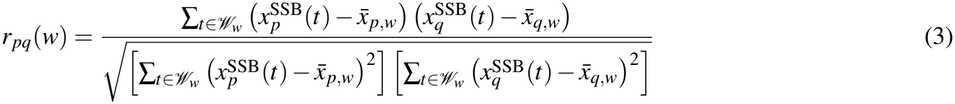

where *W*_*w*_ represents the set of time points within window *w*, and 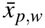 and 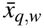 are the corresponding within-window means of the modulated signals. The resulting *N* × *N* connectivity matrix for each window is 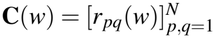, where *N* = 53 is the number of ICs. Successive windows were advanced by a predefined step size, generating a time series of connectivity matrices for subsequent dFNC state analysis. To characterize the oscillatory dynamics of FNC, we analyzed the frequency spectrum of the FNC time series using the center of frequency (CoM) and average standard deviation (AvgSD), as described by equations (4) and (5); the CoM represents the weighted mean frequency of the spectrum, defined as:

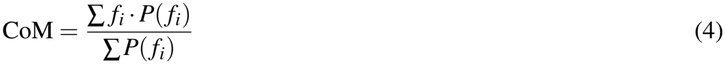

where *f*_*i*_ and *P*(*f*_*i*_) are the frequency bin and the power at frequency *f*_*i*_, respectively. Higher CoM values indicate faster connectivity fluctuations, while lower values indicate slower temporal fluctuations in functional connectivity. To summarize overall temporal variability, we calculated the AvgSD for each subject across all *M* = 1378 connections:

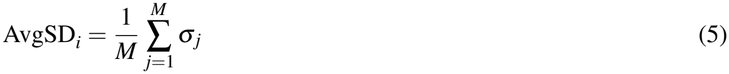

where *σ*_*j*_ is the standard deviation of the FNC spectrum for the connection *j* of the *i*-th subject. Fractional occupancy and mean dwell time were calculated to assess state transition dynamics.

Time-varying connectivity was estimated using a sliding window with a step size of 1 TR (2 seconds). The number of windows varied according to the selected window length and was calculated as (*N* = *T* − *W* + 1), where (*N*), (*T*), and (*W*) denote the number of windowed connectivity matrices, the number of time points (147 in this study), and the window length, respectively. K-means clustering was subsequently applied to the windowed connectivity matrices pooled across all 83 subjects to characterize dFNC states. We used the `Subject Exemplars` as the initialization method, with a maximum of 100,000 iterations and squared Euclidean distance (`sqEuclidean`) as the distance metric. Four recurrent connectivity states were identified across window lengths ranging from 20 to 30 TRs. The optimal number of clusters was determined using the Elbow criterion [61, 62]. For further details, see Figure 5 in the Supplementary Data (PDF). For each analysis, clustering was repeated five times, and 10 datasets were used as reference datasets for calculating the *Gap* statistic. We next investigated whether associations between positive symptoms and large-scale functional connectivity vary across temporal scales and brain-state persistence. Because psychotic symptoms may reflect complex alterations in both network communication and temporal organization, we separately evaluated the transient and persistent states in an exploratory framework. Examining these polar extremes independently allowed us to cautiously assess whether clinical severity correlates differently with brief network reconfigurations versus more prolonged states, while avoiding potential signal cancellation between opposing patterns. Because our analyses were observational and cross-sectional, these evaluations were intended to be strictly hypothesis-generating rather than confirmatory, aiming to identify candidate associations that require future replication and independent validation. Each frame, comprising 1,378 unique IC–IC connectivity pairs derived from upper triangle of the 53 × 53 FNC matrices, was assigned a cluster label following K-means clustering. We filtered the shortest- and longest-dwell frames according to the assigned state labels across subjects, yielding two subject-specific groups of frames corresponding to transient and persistent states. We then calculated the median connectivity across subjects for each of the 1,378 network pairs within each group, producing two 83 × 1,378 median connectivity frames representing the transient and persistent states. Accordingly, each of the 1,378 unique pairs was correlated with each of the four symptom dimensions using Spearman’s rank correlation, with resulting p-values corrected for multiple comparisons using the Benjamini–Hochberg false discovery rate (FDR) procedure. Finally, we assessed the robustness of the findings against chance by randomly permuting severity scores across symptom dimensions, with 40,000 permutations performed for each test. The resulting empirical p-values were corrected for multiple comparisons using the FDR procedure. Connectivity pairs that remained statistically significant after FDR correction were retained as candidate symptom-associated interactions.

## Supporting information

Repository

Pipeline

NeuroMark

## Data availability

We provided a fully reproducible proof-of-concept pipeline, with all code, data including the centroids of states, and execution instructions publicly available on GitHub (https://github.com/micheal-farzadnia/tempdycsz)

## Author contributions statement

E. F. conceptualized the study, conducted the experiments, and drafted the manuscript. V. D. C. provided guidance on developing the main ideas within the dFNC framework. Robert. E. Kass (Carnegie Mellon University) advised on the statistical analysis and interpretation of the results. M. S. contributed to manuscript editing and formatting. All authors reviewed the final manuscript.

## Acknowledgments

This work, the first component of the corresponding author’s PhD thesis, was conducted under the guidance of Professor Vince D. Calhoun (primary doctoral supervisor), Professor Marco Simões (Portuguese co-supervisor), and Professor Robert E. Kass (CMU-side supervisor), who is the Maurice Falk University Professor of Statistics and Computational Neuroscience in the Department of Statistics and Data Science, the Machine Learning Department, and the Neuroscience Institute at Carnegie Mellon University. We extend our sincere gratitude to all of them—especially to Robert for his insightful feedback regarding the completion of statistical inference pipeline. The first author would also like to take this opportunity to sincerely thank his wife, Mina Faramarzi, for her help and emotional support in completing this work. We also acknowledge the use of ChatGPT for grammar correction, proofreading, and language polishing.

