## Supplementary material for "Temporal dynamics of whole-brain connectivity states are associated with positive symptom dimensions in schizophrenia-spectrum disorders: a resting-state fMRI study": Pipeline: COBRE Scan Parameters.pdf

### COBRE Scan Information

Below is more information on the directory structure for the COBRE imaging data. Also below are the imaging parameters for each series.

**Directory structure:**
**var/www/html/dropbox/1139_anonymized/human:** internal directory structure
**/dicom OR /behavioral:** this directory is the data type. **/dicom** contains DICOM files and **/behavioral** contains timing and log files for the GATE functional task.
**/triotim:** scanner name
**/vcalhoun:** PI
**/cobre_07325:** Study Name and Study Number
**/A000XXXXX:** Participant ID
**/Session_1:** scan session number. Due to the fact that COBRE data was collected across several different sub studies, some participants have more than one scan session. The scan session numbers are chronological.

**Series Label Description**

**dti_35dir**
Diffusion tensor imaging (DTI) is a magnetic resonance imaging technique that enables the measurement of the restricted diffusion of water in tissue in order to produce neural tract images instead of using this data solely for the purpose of assigning contrast or colors to pixels in a cross sectional image.

**GATE_V01_R01, GATE_V01_R02, GATE_V01_R03, GATE_V01_R04**
During the gating task, participants passively listened to single tones (2000 or 3000 Hz) or pairs of identical (two 2000 Hz tones) or pairs of non-identical (2000 and 3000 Hz) tones. The gating task therefore exhibits the brain's ability to inhibit repetitive versus novel stimuli.

**mprage_5e/mprage_5e_RMS**
T1-weighted scans refer to a set of standard scans that depict differences in the spin-lattice (or T1) relaxation time of various tissues within the body. T1 weighted images can be acquired using either spin echo or gradient-echo sequences.

**RSTpre_V01_R01**
Subjects rest passively with their eyes open or closed. Often used as a baseline for comparison for other tasks.

**t1_midline_Sag**
T1-weighted scans refer to a set of standard scans that depict differences in the spin-lattice (or T1) relaxation time of various tissues within the body. T1 weighted images can be acquired using either spin echo or gradient-echo sequences.

**t2_tse_tra_192**
Image made with a sequence with long TR and TE to show contrast in tissues with varying T2 relaxation times; water gives a strong signal.

### mprage_5e

SIEMENS MAGNETOM TrioTim syngo MR B17

TA: 6:03 PAT: 2 Voxel size: 1.0×1.0×1.0 mm Rel. SNR: 1.00 USER: tfl_mgh_multiecho

**Properties**

| | |
|---|---|
| Prio Recon | Off |
| Before measurement | |
| After measurement | |
| Load to viewer | On |
| Inline movie | Off |
| Auto store images | On |
| Load to stamp segments | Off |
| Load images to graphic segments | Off |
| Auto open inline display | Off |
| Start measurement without further preparation | On |
| Wait for user to start | Off |
| Start measurements | single |

**Routine**

| | |
|---|---|
| Slab group 1 | |
| Slabs | 1 |
| Dist. factor | 50 % |
| Position | R2.7 A35.1 H10.8 |
| Orientation | S > T-2.8 > C2.6 |
| Phase enc. dir. | A >> P |
| Rotation | 0.00 deg |
| Phase oversampling | 0 % |
| Slice oversampling | 0.0 % |
| Slices per slab | 192 |
| FoV read | 256 mm |
| FoV phase | 100.0 % |
| Slice thickness | 1.00 mm |
| TR | 2530 ms |
| TE 1 | 1.64 ms |
| TE 2 | 3.5 ms |
| TE 3 | 5.36 ms |
| TE 4 | 7.22 ms |
| TE 5 | 9.08 ms |
| Averages | 1 |
| Concatenations | 1 |
| Filter | Prescan Normalize |
| Coil elements | HEA;HEP |

**Contrast**

| | |
|---|---|
| Magn. preparation | Non-sel. IR |
| TI | 1200 ms |
| Flip angle | 7.0 deg |
| Fat suppr. | None |
| Water suppr. | None |
| Averaging mode | Long term |
| Reconstruction | Magnitude |
| Measurements | 1 |
| Multiple series | Each measurement |

**Resolution**

| | |
|---|---|
| Base resolution | 256 |
| Phase resolution | 100 % |
| Slice resolution | 100 % |
| Phase partial Fourier | Off |
| Slice partial Fourier | Off |
| Interpolation | Off |
| PAT mode | GRAPPA |
| Accel. factor PE | 2 |
| Ref. lines PE | 32 |
| Accel. factor 3D | 1 |
| Matrix Coil Mode | Auto (Triple) |
| Reference scan mode | Integrated |
| Image Filter | Off |
| Distortion Corr. | Off |
| Unfiltered images | Off |
| Prescan Normalize | On |
| Normalize | Off |
| B1 filter | Off |
| Raw filter | Off |
| Elliptical filter | Off |

**Geometry**

| | |
|---|---|
| Multi-slice mode | Single shot |
| Series | Interleaved |

**System**

| | |
|---|---|
| Body | Off |
| HEP | On |
| HEA | On |
| Positioning mode | REF |
| Table position | H |
| Table position | 0 mm |
| MSMA | S - C - T |
| Sagittal | R >> L |
| Coronal | A >> P |
| Transversal | F >> H |
| Save uncombined | Off |
| Coil Combine Mode | Adaptive Combine |
| Auto Coil Select | Default |
| Shim mode | Tune up |
| Adjust with body coil | Off |
| Confirm freq. adjustment | Off |
| Assume Silicone | Off |
| ? Ref. amplitude 1H | 0.000 V |
| Adjustment Tolerance | Auto |
| Adjust volume | |
| Position | Isocenter |
| Orientation | Transversal |
| Rotation | 0.00 deg |
| R >> L | 350 mm |
| A >> P | 263 mm |
| F >> H | 350 mm |

**Physio**

| | |
|---|---|
| 1st Signal/Mode | None |
| Dark blood | Off |

**Inline**

| | |
|---|---|
| Subtract | Off |
| Std-Dev-Sag | Off |
| Std-Dev-Cor | Off |
| Std-Dev-Tra | Off |
| Std-Dev-Time | Off |
| MIP-Sag | Off |
| MIP-Cor | Off |
| MIP-Tra | Off |
| MIP-Time | Off |
| Save original images | On |

**Sequence**

| | |
|---|---|
| Introduction | On |
| Dimension | 3D |
| Elliptical scanning | Off |
| Asymmetric echo | Off |
| Contrasts | 5 |



SIEMENS MAGNETOM TrioTim syngo MR B17

| | |
|---|---|
| Bandwidth 1 | 651 Hz/Px |
| Bandwidth 2 | 651 Hz/Px |
| Bandwidth 3 | 651 Hz/Px |
| Bandwidth 4 | 651 Hz/Px |
| Bandwidth 5 | 651 Hz/Px |
| Flow comp. 1 | No |
| Flow comp. 2 | No |
| Flow comp. 3 | No |
| Flow comp. 4 | No |
| Flow comp. 5 | No |
| Echo spacing | 12.2 ms |
| RF pulse type | Fast |
| Gradient mode | Fast |
| Excitation | Non-sel. |
| RF spoiling | On |
| Readout polarity | Positive |
| Readout trajectory | Bipolar |
| Add. scale factor | 4.0 |
| Gradient spoiling | Integral |
| Gradient moment factor | 3.0 |
| Siemens reconstruction | On |
| Save raw k-space data | Off |
| Averaging | RMS |

### GATE_V01_R01

SIEMENS MAGNETOM TrioTim syngo MR B17

TA: 3:48 PAT: Off Voxel size: 3.8 ×3.8×3.5 mm Rel. SNR: 1.00 USER: ep2d_complex

**Properties**

| | |
|---|---|
| Prio Recon | Off |
| Before measurement | |
| After measurement | |
| Load to viewer | On |
| Inline movie | Off |
| Auto store images | On |
| Load to stamp segments | Off |
| Load images to graphic segments | Off |
| Auto open inline display | Off |
| Start measurement without further preparation | On |
| Wait for user to start | Off |
| Start measurements | single |

**Routine**

| | |
|---|---|
| Slice group 1 | |
| Slices | 33 |
| Dist. factor | 30 % |
| Position | L1.9 A8.8 H38.5 |
| Orientation | T > C-22.5 > S3.4 |
| Phase enc. dir. | A >> P |
| Rotation | 0.00 deg |
| Phase oversampling | 0 % |
| FoV read | 240 mm |
| FoV phase | 100.0 % |
| Slice thickness | 3.5 mm |
| TR | 2000 ms |
| TE | 29 ms |
| Averages | 1 |
| Concatenations | 1 |
| Filter | None |
| Coil elements | HEA;HEP |

**Contrast**

| | |
|---|---|
| MTC | Off |
| Flip angle | 75 deg |
| Fat suppr. | Fat sat. |
| Averaging mode | Long term |
| Reconstruction | Magnitude |
| Measurements | 112 |
| Delay in TR | 0 ms |
| Multiple series | Off |

**Resolution**

| | |
|---|---|
| Base resolution | 64 |
| Phase resolution | 100 % |
| Phase partial Fourier | Off |
| Interpolation | Off |
| PAT mode | None |
| Matrix Coil Mode | Triple |
| Distortion Corr. | Off |
| Prescan Normalize | Off |
| Raw filter | On |
| Elliptical filter | Off |
| Hamming | Off |

**Geometry**

| | |
|---|---|
| Multi-slice mode | Interleaved |
| Series | Ascending |
| Special sat. | None |

**System**

| | |
|---|---|
| Body | Off |
| HEP | On |
| HEA | On |
| Positioning mode | FIX |
| Table position | H |
| Table position | 0 mm |
| MSMA | S - C - T |
| Sagittal | R >> L |
| Coronal | A >> P |
| Transversal | F >> H |
| Coil Combine Mode | Adaptive Combine |
| Auto Coil Select | Default |
| Shim mode | Standard |
| Adjust with body coil | Off |
| Confirm freq. adjustment | Off |
| Assume Silicone | Off |
| ? Ref. amplitude 1H | 0.000 V |
| Adjustment Tolerance | Auto |
| Adjust volume | |
| Position | L1.9 A8.8 H38.5 |
| Orientation | T > C-22.5 > S3.4 |
| Rotation | 0.00 deg |
| R >> L | 240 mm |
| A >> P | 240 mm |
| F >> H | 150 mm |

**Physio**

| | |
|---|---|
| 1st Signal/Mode | None |

**BOLD**

| | |
|---|---|
| GLM Statistics | Off |
| Dynamic t-maps | Off |
| Starting ignore meas | 0 |
| Ignore after transition | 0 |
| Model transition states | Off |
| Temp. highpass filter | Off |
| Threshold | 4.00 |
| Paradigm size | 20 |
| Meas[1] | Baseline |
| Meas[2] | Baseline |
| Meas[3] | Baseline |
| Meas[4] | Baseline |
| Meas[5] | Baseline |
| Meas[6] | Baseline |
| Meas[7] | Baseline |
| Meas[8] | Baseline |
| Meas[9] | Baseline |
| Meas[10] | Baseline |
| Meas[11] | Active |
| Meas[12] | Active |
| Meas[13] | Active |
| Meas[14] | Active |
| Meas[15] | Active |
| Meas[16] | Active |
| Meas[17] | Active |
| Meas[18] | Active |
| Meas[19] | Active |
| Meas[20] | Active |
| Motion correction | Off |
| Spatial filter | Off |

**Sequence**

| | |
|---|---|
| Introduction | Off |
| Bandwidth | 2170 Hz/Px |



SIEMENS MAGNETOM TrioTim syngo MR B17

| | |
|---|---|
| Free echo spacing | Off |
| Echo spacing | 0.53 ms |
| EPI factor | 64 |
| RF pulse type | Normal |
| Gradient mode | Fast |

### GATE_V01_R02

SIEMENS MAGNETOM TrioTim syngo MR B17

TA: 3:48 PAT: Off Voxel size: 3.8 ×3.8×3.5 mm Rel. SNR: 1.00 USER: ep2d_complex

**Properties**

| | |
|---|---|
| Prio Recon | Off |
| Before measurement | |
| After measurement | |
| Load to viewer | On |
| Inline movie | Off |
| Auto store images | On |
| Load to stamp segments | Off |
| Load images to graphic segments | Off |
| Auto open inline display | Off |
| Start measurement without further preparation | On |
| Wait for user to start | Off |
| Start measurements | single |

**Routine**

| | |
|---|---|
| Slice group 1 | |
| Slices | 33 |
| Dist. factor | 30 % |
| Position | L1.9 A8.8 H38.5 |
| Orientation | T > C-22.5 > S3.4 |
| Phase enc. dir. | A >> P |
| Rotation | 0.00 deg |
| Phase oversampling | 0 % |
| FoV read | 240 mm |
| FoV phase | 100.0 % |
| Slice thickness | 3.5 mm |
| TR | 2000 ms |
| TE | 29 ms |
| Averages | 1 |
| Concatenations | 1 |
| Filter | None |
| Coil elements | HEA;HEP |

**Contrast**

| | |
|---|---|
| MTC | Off |
| Flip angle | 75 deg |
| Fat suppr. | Fat sat. |
| Averaging mode | Long term |
| Reconstruction | Magnitude |
| Measurements | 112 |
| Delay in TR | 0 ms |
| Multiple series | Off |

**Resolution**

| | |
|---|---|
| Base resolution | 64 |
| Phase resolution | 100 % |
| Phase partial Fourier | Off |
| Interpolation | Off |
| PAT mode | None |
| Matrix Coil Mode | Triple |
| Distortion Corr. | Off |
| Prescan Normalize | Off |
| Raw filter | On |
| Elliptical filter | Off |
| Hamming | Off |

**Geometry**

| | |
|---|---|
| Multi-slice mode | Interleaved |
| Series | Ascending |
| Special sat. | None |

**System**

| | |
|---|---|
| Body | Off |
| HEP | On |
| HEA | On |
| Positioning mode | FIX |
| Table position | H |
| Table position | 0 mm |
| MSMA | S - C - T |
| Sagittal | R >> L |
| Coronal | A >> P |
| Transversal | F >> H |
| Coil Combine Mode | Adaptive Combine |
| Auto Coil Select | Default |
| Shim mode | Standard |
| Adjust with body coil | Off |
| Confirm freq. adjustment | Off |
| Assume Silicone | Off |
| ? Ref. amplitude 1H | 0.000 V |
| Adjustment Tolerance | Auto |
| Adjust volume | |
| Position | L1.9 A8.8 H38.5 |
| Orientation | T > C-22.5 > S3.4 |
| Rotation | 0.00 deg |
| R >> L | 240 mm |
| A >> P | 240 mm |
| F >> H | 150 mm |

**Physio**

| | |
|---|---|
| 1st Signal/Mode | None |

**BOLD**

| | |
|---|---|
| GLM Statistics | Off |
| Dynamic t-maps | Off |
| Starting ignore meas | 0 |
| Ignore after transition | 0 |
| Model transition states | Off |
| Temp. highpass filter | Off |
| Threshold | 4.00 |
| Paradigm size | 20 |
| Meas[1] | Baseline |
| Meas[2] | Baseline |
| Meas[3] | Baseline |
| Meas[4] | Baseline |
| Meas[5] | Baseline |
| Meas[6] | Baseline |
| Meas[7] | Baseline |
| Meas[8] | Baseline |
| Meas[9] | Baseline |
| Meas[10] | Baseline |
| Meas[11] | Active |
| Meas[12] | Active |
| Meas[13] | Active |
| Meas[14] | Active |
| Meas[15] | Active |
| Meas[16] | Active |
| Meas[17] | Active |
| Meas[18] | Active |
| Meas[19] | Active |
| Meas[20] | Active |
| Motion correction | Off |
| Spatial filter | Off |

**Sequence**

| | |
|---|---|
| Introduction | Off |
| Bandwidth | 2170 Hz/Px |



SIEMENS MAGNETOM TrioTim syngo MR B17

| | |
|---|---|
| Free echo spacing | Off |
| Echo spacing | 0.53 ms |
| EPI factor | 64 |
| RF pulse type | Normal |
| Gradient mode | Fast |

### GATE_V01_R03

SIEMENS MAGNETOM TrioTim syngo MR B17

TA: 3:48 PAT: Off Voxel size: 3.8 ×3.8×3.5 mm Rel. SNR: 1.00 USER: ep2d_complex

**Properties**

| | |
|---|---|
| Prio Recon | Off |
| Before measurement | |
| After measurement | |
| Load to viewer | On |
| Inline movie | Off |
| Auto store images | On |
| Load to stamp segments | Off |
| Load images to graphic segments | Off |
| Auto open inline display | Off |
| Start measurement without further preparation | On |
| Wait for user to start | Off |
| Start measurements | single |

**Routine**

| | |
|---|---|
| Slice group 1 | |
| Slices | 33 |
| Dist. factor | 30 % |
| Position | L1.9 A8.8 H38.5 |
| Orientation | T > C-22.5 > S3.4 |
| Phase enc. dir. | A >> P |
| Rotation | 0.00 deg |
| Phase oversampling | 0 % |
| FoV read | 240 mm |
| FoV phase | 100.0 % |
| Slice thickness | 3.5 mm |
| TR | 2000 ms |
| TE | 29 ms |
| Averages | 1 |
| Concatenations | 1 |
| Filter | None |
| Coil elements | HEA;HEP |

**Contrast**

| | |
|---|---|
| MTC | Off |
| Flip angle | 75 deg |
| Fat suppr. | Fat sat. |
| Averaging mode | Long term |
| Reconstruction | Magnitude |
| Measurements | 112 |
| Delay in TR | 0 ms |
| Multiple series | Off |

**Resolution**

| | |
|---|---|
| Base resolution | 64 |
| Phase resolution | 100 % |
| Phase partial Fourier | Off |
| Interpolation | Off |
| PAT mode | None |
| Matrix Coil Mode | Triple |
| Distortion Corr. | Off |
| Prescan Normalize | Off |
| Raw filter | On |
| Elliptical filter | Off |
| Hamming | Off |

**Geometry**

| | |
|---|---|
| Multi-slice mode | Interleaved |
| Series | Ascending |
| Special sat. | None |

**System**

| | |
|---|---|
| Body | Off |
| HEP | On |
| HEA | On |
| Positioning mode | FIX |
| Table position | H |
| Table position | 0 mm |
| MSMA | S - C - T |
| Sagittal | R >> L |
| Coronal | A >> P |
| Transversal | F >> H |
| Coil Combine Mode | Adaptive Combine |
| Auto Coil Select | Default |
| Shim mode | Standard |
| Adjust with body coil | Off |
| Confirm freq. adjustment | Off |
| Assume Silicone | Off |
| ? Ref. amplitude 1H | 0.000 V |
| Adjustment Tolerance | Auto |
| Adjust volume | |
| Position | L1.9 A8.8 H38.5 |
| Orientation | T > C-22.5 > S3.4 |
| Rotation | 0.00 deg |
| R >> L | 240 mm |
| A >> P | 240 mm |
| F >> H | 150 mm |

**Physio**

| | |
|---|---|
| 1st Signal/Mode | None |

**BOLD**

| | |
|---|---|
| GLM Statistics | Off |
| Dynamic t-maps | Off |
| Starting ignore meas | 0 |
| Ignore after transition | 0 |
| Model transition states | Off |
| Temp. highpass filter | Off |
| Threshold | 4.00 |
| Paradigm size | 20 |
| Meas[1] | Baseline |
| Meas[2] | Baseline |
| Meas[3] | Baseline |
| Meas[4] | Baseline |
| Meas[5] | Baseline |
| Meas[6] | Baseline |
| Meas[7] | Baseline |
| Meas[8] | Baseline |
| Meas[9] | Baseline |
| Meas[10] | Baseline |
| Meas[11] | Active |
| Meas[12] | Active |
| Meas[13] | Active |
| Meas[14] | Active |
| Meas[15] | Active |
| Meas[16] | Active |
| Meas[17] | Active |
| Meas[18] | Active |
| Meas[19] | Active |
| Meas[20] | Active |
| Motion correction | Off |
| Spatial filter | Off |

**Sequence**

| | |
|---|---|
| Introduction | Off |
| Bandwidth | 2170 Hz/Px |



SIEMENS MAGNETOM TrioTim syngo MR B17

| | |
|---|---|
| Free echo spacing | Off |
| Echo spacing | 0.53 ms |
| EPI factor | 64 |
| RF pulse type | Normal |
| Gradient mode | Fast |

### RSTpre_V01_R01

SIEMENS MAGNETOM TrioTim syngo MR B17

TA: 5:04 PAT: Off Voxel size: 3.8 ×3.8×3.5 mm Rel. SNR: 1.00 USER: ep2d_complex

**Properties**

| | |
|---|---|
| Prio Recon | Off |
| Before measurement | |
| After measurement | |
| Load to viewer | On |
| Inline movie | Off |
| Auto store images | On |
| Load to stamp segments | Off |
| Load images to graphic segments | Off |
| Auto open inline display | Off |
| Start measurement without further preparation | On |
| Wait for user to start | Off |
| Start measurements | single |

**Routine**

| | |
|---|---|
| Slice group 1 | |
| Slices | 33 |
| Dist. factor | 30 % |
| Position | L1.9 A8.8 H38.5 |
| Orientation | T > C-22.5 > S3.4 |
| Phase enc. dir. | A >> P |
| Rotation | 0.00 deg |
| Phase oversampling | 0 % |
| FoV read | 240 mm |
| FoV phase | 100.0 % |
| Slice thickness | 3.5 mm |
| TR | 2000 ms |
| TE | 29 ms |
| Averages | 1 |
| Concatenations | 1 |
| Filter | None |
| Coil elements | HEA;HEP |

**Contrast**

| | |
|---|---|
| MTC | Off |
| Flip angle | 75 deg |
| Fat suppr. | Fat sat. |
| Averaging mode | Long term |
| Reconstruction | Magnitude |
| Measurements | 150 |
| Delay in TR | 0 ms |
| Multiple series | Off |

**Resolution**

| | |
|---|---|
| Base resolution | 64 |
| Phase resolution | 100 % |
| Phase partial Fourier | Off |
| Interpolation | Off |
| PAT mode | None |
| Matrix Coil Mode | Triple |
| Distortion Corr. | Off |
| Prescan Normalize | Off |
| Raw filter | On |
| Elliptical filter | Off |
| Hamming | Off |

**Geometry**

| | |
|---|---|
| Multi-slice mode | Interleaved |
| Series | Ascending |
| Special sat. | None |

**System**

| | |
|---|---|
| Body | Off |
| HEP | On |
| HEA | On |
| Positioning mode | FIX |
| Table position | H |
| Table position | 0 mm |
| MSMA | S - C - T |
| Sagittal | R >> L |
| Coronal | A >> P |
| Transversal | F >> H |
| Coil Combine Mode | Adaptive Combine |
| Auto Coil Select | Default |
| Shim mode | Standard |
| Adjust with body coil | Off |
| Confirm freq. adjustment | Off |
| Assume Silicone | Off |
| ? Ref. amplitude 1H | 0.000 V |
| Adjustment Tolerance | Auto |
| Adjust volume | |
| Position | L1.9 A8.8 H38.5 |
| Orientation | T > C-22.5 > S3.4 |
| Rotation | 0.00 deg |
| R >> L | 240 mm |
| A >> P | 240 mm |
| F >> H | 150 mm |

**Physio**

| | |
|---|---|
| 1st Signal/Mode | None |

**BOLD**

| | |
|---|---|
| GLM Statistics | Off |
| Dynamic t-maps | Off |
| Starting ignore meas | 0 |
| Ignore after transition | 0 |
| Model transition states | Off |
| Temp. highpass filter | Off |
| Threshold | 4.00 |
| Paradigm size | 20 |
| Meas[1] | Baseline |
| Meas[2] | Baseline |
| Meas[3] | Baseline |
| Meas[4] | Baseline |
| Meas[5] | Baseline |
| Meas[6] | Baseline |
| Meas[7] | Baseline |
| Meas[8] | Baseline |
| Meas[9] | Baseline |
| Meas[10] | Baseline |
| Meas[11] | Active |
| Meas[12] | Active |
| Meas[13] | Active |
| Meas[14] | Active |
| Meas[15] | Active |
| Meas[16] | Active |
| Meas[17] | Active |
| Meas[18] | Active |
| Meas[19] | Active |
| Meas[20] | Active |
| Motion correction | Off |
| Spatial filter | Off |

**Sequence**

| | |
|---|---|
| Introduction | Off |
| Bandwidth | 2170 Hz/Px |



SIEMENS MAGNETOM TrioTim syngo MR B17

| | |
|---|---|
| Free echo spacing | Off |
| Echo spacing | 0.53 ms |
| EPI factor | 64 |
| RF pulse type | Normal |
| Gradient mode | Fast |

### t2_tse_tra_192

SIEMENS MAGNETOM TrioTim syngo MR B17

TA: 3:08 PAT: 2 Voxel size: 1.1×1.1×1.5 mm Rel. SNR: 1.00 SIEMENS: tse

**Properties**

| | |
|---|---|
| Prio Recon | Off |
| Before measurement | |
| After measurement | |
| Load to viewer | On |
| Inline movie | Off |
| Auto store images | On |
| Load to stamp segments | Off |
| Load images to graphic segments | Off |
| Auto open inline display | Off |
| Start measurement without further preparation | On |
| Wait for user to start | Off |
| Start measurements | single |

**Routine**

| | |
|---|---|
| Slice group 1 | |
| Slices | 120 |
| Dist. factor | 0 % |
| Position | L0.9 A32.1 H4.9 |
| Orientation | T > C-4.3 > S1.7 |
| Phase enc. dir. | R >> L |
| Rotation | 90.00 deg |
| Phase oversampling | 12 % |
| FoV read | 220 mm |
| FoV phase | 100.0 % |
| Slice thickness | 1.5 mm |
| TR | 15500 ms |
| TE | 77 ms |
| Averages | 1 |
| Concatenations | 1 |
| Filter | Prescan Normalize, Elliptical filter |
| Coil elements | HEA;HEP |

**Contrast**

| | |
|---|---|
| MTC | Off |
| Magn. preparation | None |
| Flip angle | 155 deg |
| Fat suppr. | None |
| Water suppr. | None |
| Restore magn. | Off |
| Averaging mode | Short term |
| Reconstruction | Magnitude |
| Measurements | 1 |
| Multiple series | Each measurement |

**Resolution**

| | |
|---|---|
| Base resolution | 192 |
| Phase resolution | 100 % |
| Phase partial Fourier | Off |
| Trajectory | Cartesian |
| Interpolation | Off |
| PAT mode | GRAPPA |
| Accel. factor PE | 2 |
| Ref. lines PE | 26 |
| Matrix Coil Mode | Auto (Triple) |
| Reference scan mode | Integrated |
| Image Filter | Off |
| Distortion Corr. | Off |
| Unfiltered images | Off |
| Prescan Normalize | On |
| Normalize | Off |
| B1 filter | Off |
| Raw filter | Off |
| Elliptical filter | On |
| Mode | Inplane |

**Geometry**

| | |
|---|---|
| Multi-slice mode | Interleaved |
| Series | Interleaved |
| Special sat. | None |
| Tim CT mode | Off |

**System**

| | |
|---|---|
| Body | Off |
| HEP | On |
| HEA | On |
| Positioning mode | REF |
| Table position | H |
| Table position | 0 mm |
| MSMA | S - C - T |
| Sagittal | R >> L |
| Coronal | A >> P |
| Transversal | F >> H |
| Save uncombined | Off |
| Coil Combine Mode | Adaptive Combine |
| Auto Coil Select | Default |
| Shim mode | Standard |
| Adjust with body coil | Off |
| Confirm freq. adjustment | Off |
| Assume Silicone | Off |
| ? Ref. amplitude 1H | 0.000 V |
| Adjustment Tolerance | Auto |
| Adjust volume | |
| Position | L0.9 A32.1 H4.9 |
| Orientation | T > C-4.3 > S1.7 |
| Rotation | 90.00 deg |
| A >> P | 220 mm |
| R >> L | 220 mm |
| F >> H | 180 mm |

**Physio**

| | |
|---|---|
| 1st Signal/Mode | None |
| Dark blood | Off |
| Resp. control | Off |

**Inline**

| | |
|---|---|
| Subtract | Off |
| Std-Dev-Sag | Off |
| Std-Dev-Cor | Off |
| Std-Dev-Tra | Off |
| Std-Dev-Time | Off |
| MIP-Sag | Off |
| MIP-Cor | Off |
| MIP-Tra | Off |
| MIP-Time | Off |
| Save original images | On |

**Sequence**

| | |
|---|---|
| Introduction | On |
| Dimension | 2D |
| Compensate T2 decay | Off |
| Reduce Motion Sens. | Off |



SIEMENS MAGNETOM TrioTim syngo MR B17

| | |
|---|---|
| Contrasts | 1 |
| Bandwidth | 199 Hz/Px |
| Flow comp. | No |
| Allowed delay | 60 s |
| Echo spacing | 11 ms |
| Define | Turbo factor |
| Turbo factor | 11 |
| Echo trains per slice | 11 |
| RF pulse type | Fast |
| Gradient mode | Normal |

### dti_35dir

SIEMENS MAGNETOM TrioTim syngo MR B17

TA: 5:42 PAT: 2 Voxel size: 2.0×2.0×2.0 mm Rel. SNR: 1.00 SIEMENS: ep2d_diff

**Properties**

| | |
|---|---|
| Prio Recon | Off |
| Before measurement | |
| After measurement | |
| Load to viewer | On |
| Inline movie | Off |
| Auto store images | On |
| Load to stamp segments | Off |
| Load images to graphic segments | Off |

| | |
|---|---|
| Special sat. | None |

**System**

| | |
|---|---|
| Body | Off |
| HEP | On |
| HEA | On |
| Positioning mode | FIX |
| Table position | H |
| Table position | 0 mm |
| MSMA | S - C - T |
