## Supplementary material for "Temporal dynamics of whole-brain connectivity states are associated with positive symptom dimensions in schizophrenia-spectrum disorders: a resting-state fMRI study": Pipeline: main.m

```
run('fd20.m')
run('fd21.m')
run('fd22.m')
run('fd23.m')
run('fd24.m')
run('fd25.m')
run('fd26.m')
run('fd27.m')
run('fd28.m')
run('fd29.m')
run('fd30.m')
ix=[ix20 ix21 ix22 ix23 ix24 ix25 ix26 ix27 ix28 ix29 ix30];
save('ix20.mat' ,'ix20');
```
