## Supplementary material for "Temporal dynamics of whole-brain connectivity states are associated with positive symptom dimensions in schizophrenia-spectrum disorders: a resting-state fMRI study": Pipeline: rn.m

```
clc
clear
% cd('../rp/')
% run('main.m')
%cd('../sens/ssb20/')
cd('./ssb20/')
run('ssb20.m')
cd('../ssb21/')
run('ssb21.m')
cd('../ssb22/')
run('ssb22.m')
cd('../ssb23/')
run('ssb23.m')
cd('../ssb24/')
run('ssb24.m')
cd('../ssb25/')
run('ssb25.m')
cd('../ssb26/')
run('ssb26.m')
cd('../ssb27/')
run('ssb27.m')
cd('../ssb28/')
run('ssb28.m')
cd('../ssb29/')
run('ssb29.m')
cd('../ssb30/')
run('ssb30.m')
disp('Finished!')
```
