## Supplementary figures and images for "Temporal dynamics of whole-brain connectivity states are associated with positive symptom dimensions in schizophrenia-spectrum disorders: a resting-state fMRI study"

### fncosci.jpeg

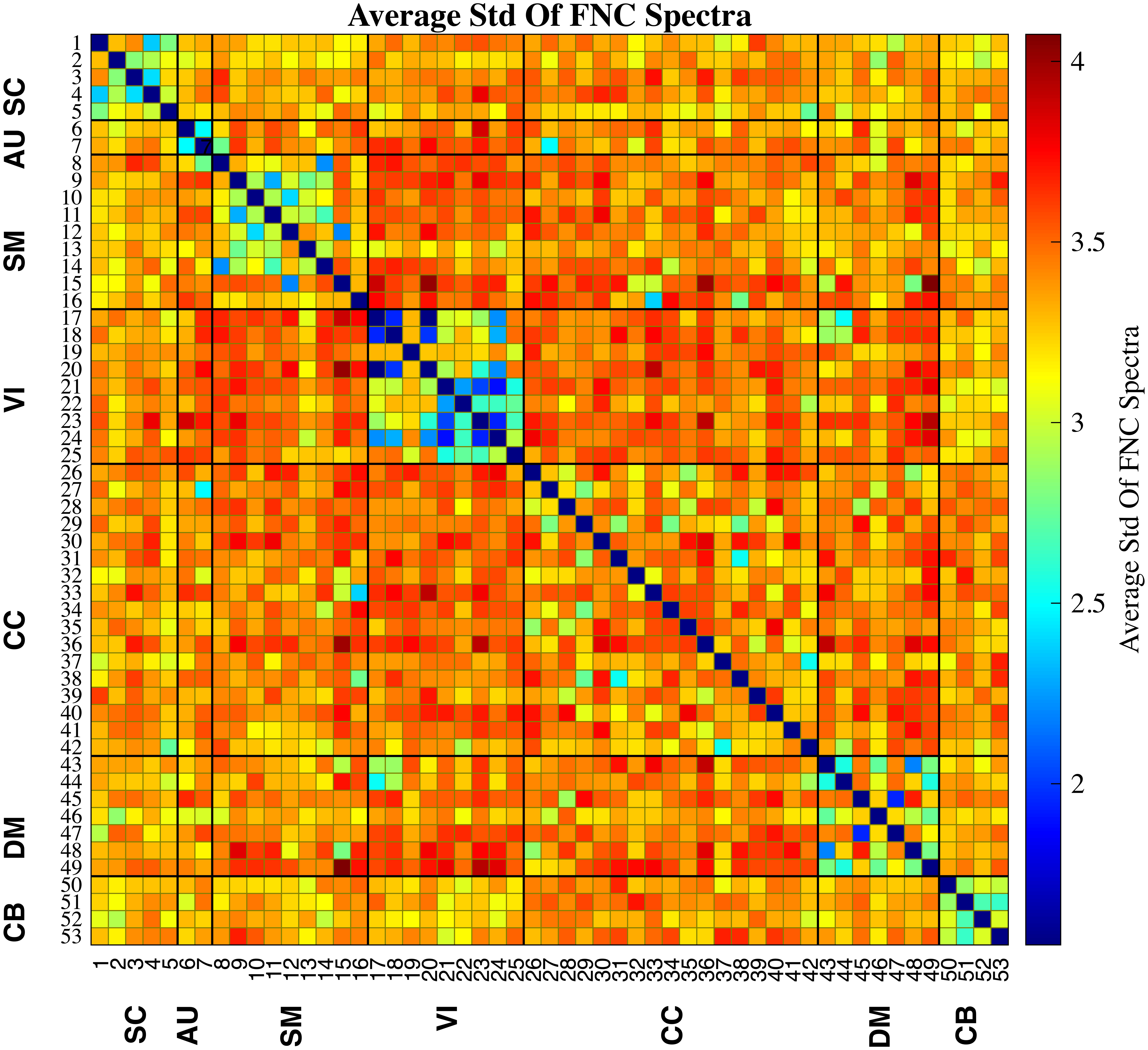
